# Potassium homeostasis modulates protonmotive force partitioning in *Mycobacterium tuberculosis*

**DOI:** 10.64898/2026.12.22.776166

**Authors:** Alexander M. Chong, Claire V. Mulholland, Chen-Yi Cheung, Thomas J. Wiggins, Mei Chen, Jinhua Cui, Gregory M. Cook, Michael Berney

**Author notes:** Corresponding Author: Michael Berney.

## Abstract

*Mycobacterium tuberculosis* (*Mtb*) maintains an energized membrane across environments ranging from acidic phagosomes to the neutral and mildly alkaline interior of liquefied caseum. Because *Mtb* maintains its cytoplasmic pH near 7.6, increasing extracellular pH diminishes the transmembrane pH gradient (ΔpH), shifting the burden of sustaining the protonmotive force onto the membrane potential (ΔΨ). How *Mtb* manages the interconversion of these two equivalent driving forces as a function of external pH remains unknown. Here, we identify Rv3200c, a predicted MthK-like K⁺ channel, as a key component of this process and demonstrate that Rv3200c-dependent K⁺ homeostasis prevents membrane hyperpolarization when ΔpH diminishes. Deletion of *Rv3200c* progressively impaired growth with increasing extracellular pH in a K^+^-dependent manner. The Δ*Rv3200c* mutant was selectively sensitive to growth inhibition by the ionophores nigericin (H^+^ / K^+^) and monensin (H^+^ / Na^+^) that dissipate ΔpH in an electroneutral manner, suggesting that the requirement for Rv3200c arises from the dissipation of ΔpH rather than elevated extracellular pH *per se*. Following an acute shift to pH 7.4, the wild type and complemented strains maintained intracellular K^+^ levels and increased their oxygen consumption rate, whereas Δ*Rv3200c* lost K^+^, accumulated Na^+^, became hyperpolarized, and failed to increase oxygen consumption. Loss of Rv3200c also reduced competitive fitness in the lungs and spleens of both C57BL/6 and C3HeB/FeJ mice. Together, our data strongly suggest that Rv3200c functions as an electrogenic K^+^ channel that allows *Mtb* to balance the chemical and electrical components of the protonmotive force, particularly when ΔpH is low.

**Significance:** *Mycobacterium tuberculosis* (*Mtb*) must maintain bioenergetic homeostasis across dynamic host microenvironments. The *Mtb* inner membrane holds electrical and pH gradients that, together, power numerous cellular functions like ATP synthesis. Bacteria can interconvert between these two gradients to maintain a steady-state across changing environments, but little is known about the mechanism underlying this process in *Mtb*. We identify the putative MthK-like K^+^ channel Rv3200c as a key component of this process, particularly when the pH gradient is reduced. Without *Rv3200c*, *Mtb* loses control of its electrical gradient, accompanied by respiratory dysfunction despite maintenance of adenylate energy charge. Furthermore, we show that *Rv3200c* confers a competitive fitness advantage in two murine models of *Mtb* infection. Our study proposes a model in which Rv3200c facilitates K^+^ influx to control the electrical gradient in *Mtb*.

## Introduction

During infection, *Mycobacterium tuberculosis* (*Mtb*) encounters a broad range of pH conditions within the host. Depending on macrophage activation and phagosome maturation, the acidic pH of intracellular compartments can range from pH ∼ 4.5 to 6.5^1^. *Mtb* that escapes the phagosome may conversely encounter the near-neutral pH of the macrophage cytosol (pH ∼ 7.2)^2^. Conditions within granulomas and pulmonary tissue may further diversify the pH environments *Mtb* is exposed to. For instance, the pH of liquefied caseum and granuloma-like lesions has been shown to range from neutral to mildly alkaline in several animal models of tuberculosis (TB), including C3HeB/FeJ mice^3,4^, rabbits^5^, and guinea pigs^6^. In addition, tissue samples from patients with TB exhibited pH values ranging from 5.0 to 7.2, with values above 7.0 corresponding to samples with severe necrosis^7^. Therefore, understanding how *Mtb* adapts across a wide range of physiologically relevant pH values is essential for defining its response to the host environment.

To maintain viability across these diverse host environments, *Mtb* depends on the protonmotive force (PMF), the electrochemical gradient that drives ATP synthesis and many secondary active transport processes^8–10^. The PMF is determined by the contributions of two interdependent components: the transmembrane pH gradient (ΔpH) and the electrical membrane potential (ΔΨ)^11^. To maintain bioenergetic homeostasis across diverse environmental stimuli and physiologic demands, bacteria can adjust the relative contributions of ΔpH and ΔΨ to the PMF^12,13^. While antiporters (Na^+^/H^+^, K^+^/H^+^) and proton-pumping enzymes (i.e. NADH dehydrogenase)^14^ often support PMF partitioning in bacteria, the mechanisms underlying the balance between ΔpH and ΔΨ in *Mtb* are poorly understood. Because *Mtb* tightly regulates its intracellular pH at ∼ 7.6^15^, ΔpH is largely governed by extracellular pH while ΔΨ is determined by the distribution of ions across the cytoplasmic membrane. As a result, as extracellular pH increases, ΔpH is reduced, increasing reliance on ΔΨ to maintain an energized membrane^16^.

Modulation of the ΔΨ is inherently linked to ion flux as it reflects the distribution of charge across the inner membrane. As the dominant intracellular cation, potassium (K^+^) plays an important role in modulating ΔΨ, while also supporting osmoregulation, intracellular pH homeostasis, and enzyme activity in the cell^17,18^. Bacteria maintain K^+^ homeostasis through multiple uptake systems with distinct affinities and regulatory properties. For instance, the constitutively active, low-affinity Trk system generally supports K^+^ uptake under replete conditions, whereas the inducible, high-affinity Kdp system becomes important during K^+^ limitation^17^. In addition to transporters, many bacteria encode a tetrameric K^+^ channel that permits passive ion movement down its electrochemical gradient at up to 10^8^ ions per second, which is substantially greater than transport rates achieved by carrier-type transporters^17^.

*Mtb* encodes several predicted K^+^ transport systems, including the Trk and Kdp systems, encoded by *ceoBC* and *kdpFABC/DE*, respectively, as well as the uncharacterized *Rv3200c*. *CeoBC* is important for cholesterol metabolism and host colonization, but does not appear to regulate membrane potential^19^, leaving unresolved which K^+^ transporter or channel fulfills this function. Furthermore, an *Mtb* Δ*kdpDE* Δ*kdpFABC* Δ*ceoBC* mutant exhibited greater uptake of ^86^Rb^+^ (a radioactive tracer analog of K⁺) than the wild type strain, supporting the existence of an additional K^+^ uptake pathway, potentially mediated by an ion channel^20^.

Rv3200c emerges as a strong candidate for this role. Its orthologs in both *Mycobacterium smegmatis* (MchK) and *Corynebacterium glutamicum* (CglK) have been implicated in K^+^ homeostasis^21,22^. Structural prediction also supports assignment to a K⁺ channel family: FoldSeek identifies MthK, a calcium-gated K^+^ channel in *Methanobacter thermoautotrophicum*, as the closest structural homolog to an AlphaFold3-predicted Rv3200c monomer (Fig. S1). Furthermore, amino acid sequence analysis reveals the canonical TxGYGD K^+^ selectivity filter motif^23,24^ and AlphaFold3 predicts a Rv3200c homo-tetramer with K^+^ ions occupying the filter (Fig. S1). Though these features do not directly establish ion conductance, they strongly support its annotation as a K^+^ channel. We therefore refer to Rv3200c as a predicted K^+^ channel and sought to define its physiological function.

Here, we show that *Mtb* relies on Rv3200c-dependent K^+^ homeostasis to regulate its ΔΨ as ΔpH diminishes. Our findings link the requirement for *Rv3200c* to the loss of ΔpH and suggest that electrogenic K^+^ influx or retention limits membrane hyperpolarization as the balance between the chemical and electrical components of the PMF shifts. Loss of *Rv3200c* also reduced competitive fitness in two mouse backgrounds, establishing a role for this gene during infection.

## RESULTS

### Rv3200c is required for growth at elevated extracellular pH in a K^+^-dependent manner

We generated targeted deletion mutants of *Rv3200c* (Δ*Rv3200c*) in virulent *Mtb* H37Rv and attenuated mc^2^6230 (H37Rv ΔRD1 ΔpanCD)^25^ backgrounds by specialized transduction^26^ and complemented the mutants with *Rv3200c* under the control of its native promoter. Because the MchK and CglK orthologs have been implicated in adaptation to acidic pH^21,22^, we evaluated the growth of Δ*Rv3200c* across a range of pH values. Δ*Rv3200c* grew comparably to the wild type and the complemented strain in 7H9 broth medium at pH 6.0, exhibited a growth defect at pH 6.7, and was most severely impaired at pH 7.4 (Fig. 1A-B). We then tested whether this growth phenotype was dependent on K^+^ availability. At pH 7.4, all three strains grew similarly in K^+^-limiting medium (monopotassium phosphate substituted with monosodium phosphate in the 7H9 broth base recipe) without added KCl, whereas supplementation with 7 mM KCl, approximately the concentration present in standard 7H9 medium^27^, revealed a pronounced growth defect in Δ*Rv3200c* (Fig. 1C-D). Increasing KCl to 70 mM also inhibited growth of the wild type and complemented strains, suggesting an additional inhibitory effect at elevated K^+^ concentrations (Fig. 1C-D). Equimolar choline chloride (ChCl) did not reproduce the phenotype (Fig. 1C-D), excluding chloride concentration or osmolarity as likely explanations. The K^+^-dependent phenotype was less pronounced at pH 6.7 and absent at pH 6.0 across all KCl concentrations tested (Fig. S2).

**Figure 1.**
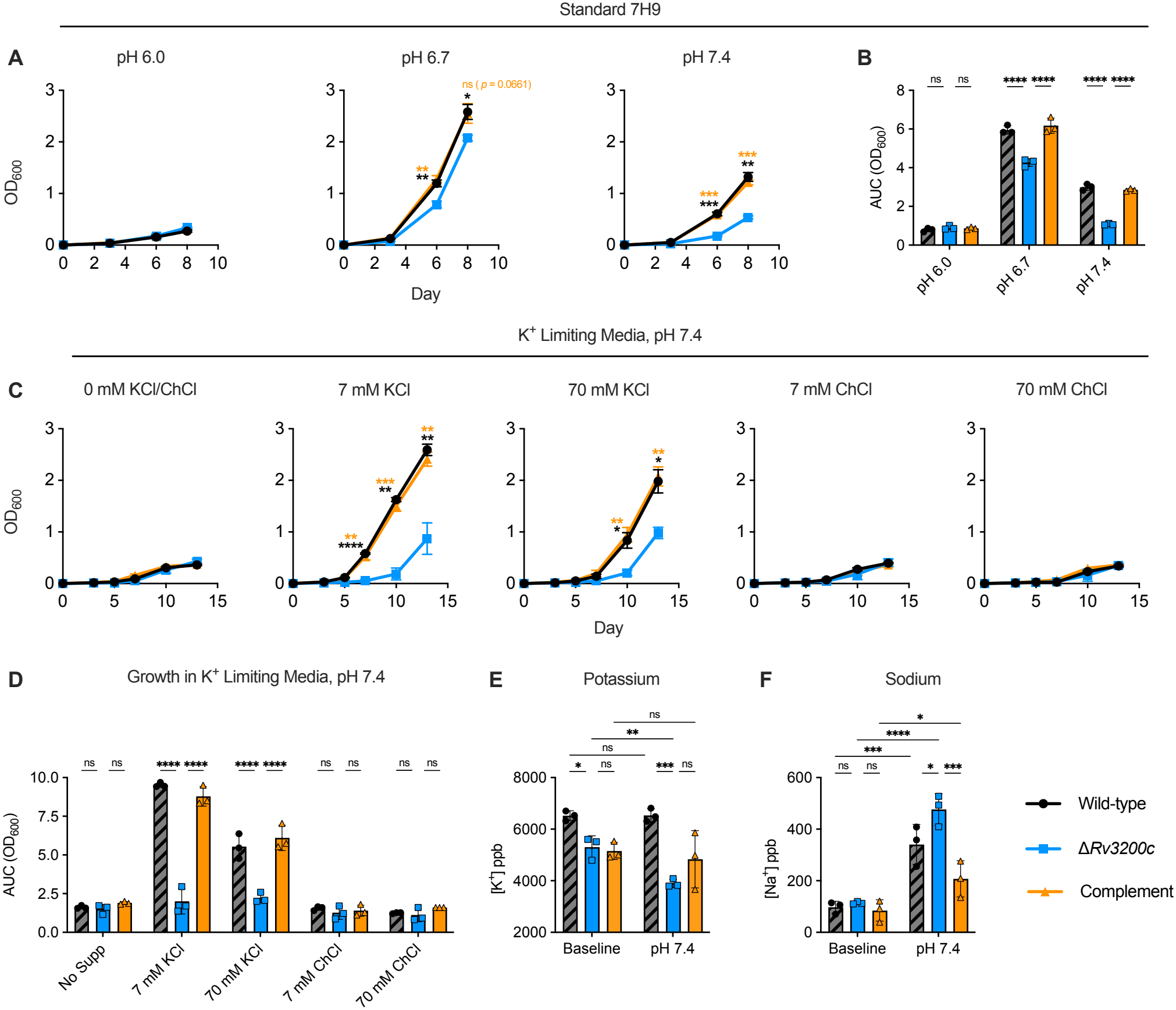
Rv3200c-mediated K^+^ homeostasis is required for optimal growth of Mtb in a pH-dependent manner. A) Growth curves of *Mtb* strains cultured in standard 7H9 at pH 6.0, 6.7, and 7.4. B) Growth from panel A quantified as area under the curve (AUC). C) Growth curves of *Mtb* strains cultured in K^+^-limiting media at pH 7.4 supplemented with either 0 mM, 7 mM, or 70 mM KCl and choline chloride (ChCl) controls at equivalent concentrations. D) Growth from panel C quantified as AUC. Additional growth data for *Mtb* strains in K^+^-limiting media at pH 6.0 and 6.7 are shown in Figure S2. Details on growth media preparation are described in Methods. Data in panels A-D are shown as means ± SD (n = 3 biological replicates) from one experiment that was repeated at least once with similar results. A two-way ANOVA with Dunnett’s multiple comparisons test was performed, with significant statistics shown for comparisons between Δ*Rv3200c* (blue) and wild type (black) or the complement (orange). *\*p < 0.05, **p < 0.01, ***p < 0.001, ****p < 0.0001*. Strains for panels A-D were in a virulent background (H37Rv). E-F) Measurement of intracellular E) potassium (K^+^) and F) sodium (Na^+^) by inductively coupled plasma mass spectrometry (ICP-MS) before and after a 20 minute incubation in 7H9 at pH 7.4. Data in panels E-F represent means ± SD (n = 3 biological replicates) from one independent experiment. Two samples from each culture were extracted separately and their ICP-MS measurements were averaged before statistical analysis. Samples were normalized by cell density prior to cell lysate extraction. Supernatant from the last wash with deionized H_2_O (dH_2_O) was processed in parallel and subtracted from cation abundances for samples. An independent experiment produced directionally consistent results in which wild type and complemented bacteria maintained K^+^ homeostasis while Δ*Rv3200c* failed to do so (Fig. S3). Two-way ANOVA with Tukey’s multiple comparisons test, with significant statistics shown. *\*p < 0.05, **p < 0.01, ***p < 0.001, ****p < 0.0001*. Strains for panels E-F were in an avirulent background (mc^2^6230).

Our growth data suggested that the impaired growth of Δ*Rv3200c* at pH 7.4 is a consequence of perturbed K^+^ transport. To test this hypothesis, we measured cellular K^+^ in *Mtb* cell lysates before and after an acute shift to pH 7.4 by inductively coupled plasma mass spectrometry (ICP-MS). Δ*Rv3200c* contained less K^+^ than wild type at baseline, with the difference increasing following the pH shift (Fig. 1E, S3). To determine whether the change in intracellular K^+^ was accompanied by a broader disturbance in monovalent cations, we also measured intracellular sodium (Na^+^) under the same conditions. Here, we found that Na^+^ increased in all strains following the shift but accumulated to the highest levels in Δ*Rv3200c* (Fig. 1F, S3), raising the possibility of a Na^+^-mediated charge compensation in the absence of *Rv3200c*. Together, these findings establish a requirement for Rv3200c in maintaining cellular K^+^ homeostasis that becomes particularly important at elevated extracellular pH.

### Rv3200c is required when the chemical component of the PMF is diminished

The pH-dependent phenotype we observed suggested that Rv3200c becomes particularly important when the transmembrane pH gradient (ΔpH) decreases. To investigate this possibility, we compared the susceptibility of Δ*Rv3200c*, wild type, and the complemented strain to ionophores that perturb different components of the PMF (Fig. 2A)^28–30^. Δ*Rv3200c* was more susceptible to nigericin and monensin, electroneutral cation/proton antiporters that primarily dissipate ΔpH (Fig. 2B). In contrast, all three strains exhibited comparable minimum inhibitory concentrations (MICs) for valinomycin, which facilitates K^+^ transport and can dissipate ΔΨ depending on the prevalent ion gradients (Fig. 2B). In cells treated with either nigericin or monensin, dissipation of ΔpH increases the relative contribution of ΔΨ to the PMF^31^. To determine how extracellular pH influences these effects, we measured ionophore susceptibility at pH 7.4. The differences in nigericin and monensin susceptibility between Δ*Rv3200c* and the control strains increased at pH 7.4, whereas valinomycin MICs remained comparable (Fig. 2C). These findings support a specific requirement for Rv3200c under conditions that collapse ΔpH as a function of pH, consistent with a role in maintaining membrane energetics as the relative contributions of ΔpH and ΔΨ to the PMF change.

**Figure 2.**
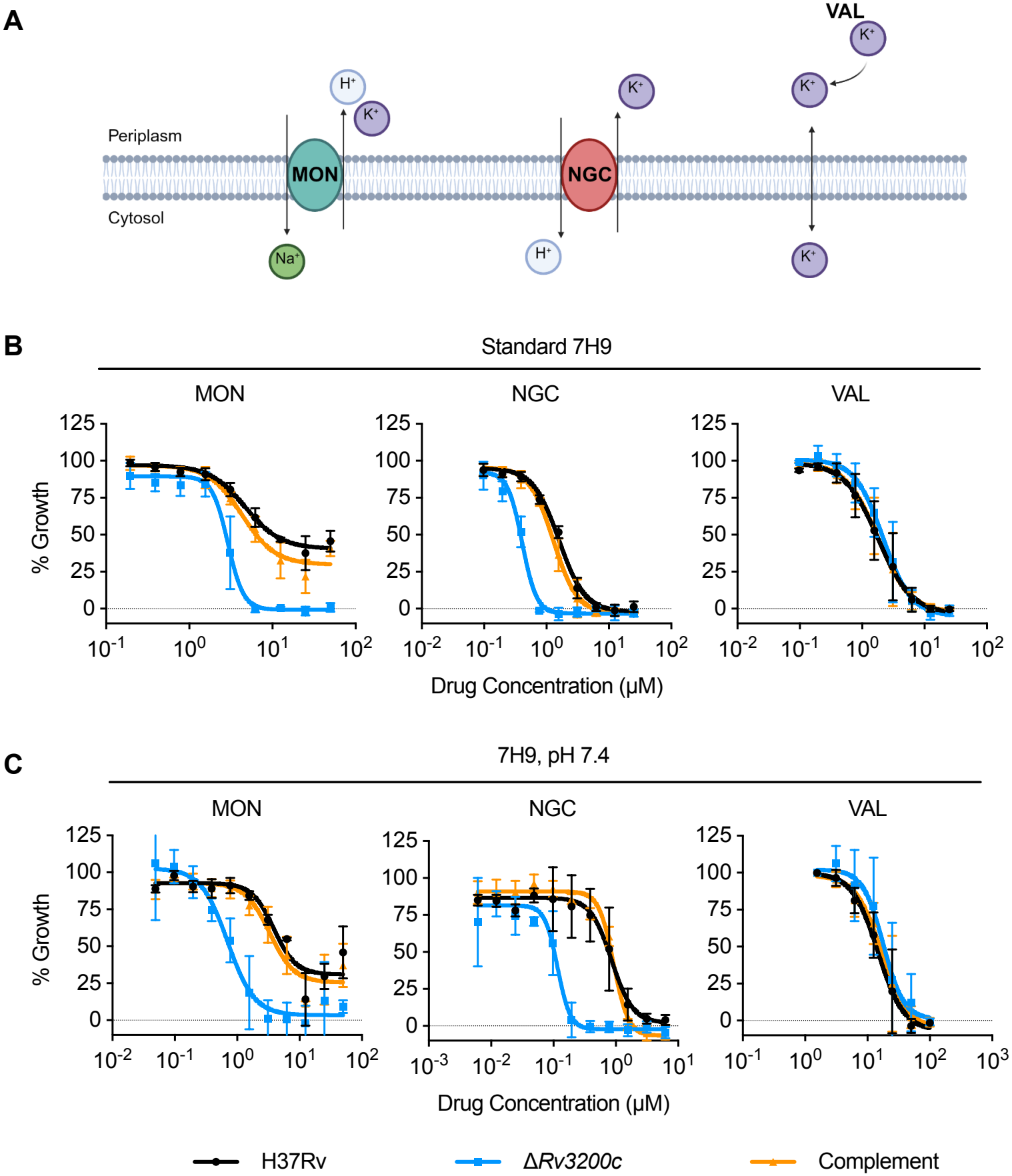
Selective sensitivity to ΔpH-dissipating ionophores suggests ΔpH as the basis for Δ*Rv3200c*’s growth defect at pH 7.4. A) Modes of action of ionophore compounds monensin (MON), nigericin (NGC), and valinomycin (VAL) for which minimum inhibitory concentrations (MICs) were determined. MICs were performed in B) standard 7H9 and C) 7H9 at pH 7.4. Growth was measured by OD_600_ and data are shown as percent growth relative to the DMSO no-drug control. The horizontal dashed line indicates zero percent growth. Data in all panels are represented as means ± SD of two replicate wells collated from two independent experiments (n = 4). Strains for panels B-C were in a virulent background (H37Rv). MIC_90_ values and 95% confidence intervals are reported in Table S1. Panel A was made with Biorender.com.

### Loss of *Rv3200c* causes membrane hyperpolarization and impairs respiratory adaptation at pH 7.4

Because bacteria are known to interconvert ΔpH and ΔΨ as a function of external pH^13^, and electrogenic K^+^ influx can counterbalance membrane polarization^32^, we investigated whether loss of *Rv3200c* alters the PMF and / or its components. We estimated ΔΨ ([^14^C]methyltriphenylphosphonium uptake) and ΔpH ([^14^C]methylamine uptake)^33^, then calculated the PMF from these components before and after an acute shift to pH 7.4 (Fig. 3A-C). Under baseline conditions, Δ*Rv3200c* exhibited comparable ΔΨ (Fig. 3A), slightly more acidic intracellular pH (Fig. 3B), and a comparable PMF to wild type and the complement (Fig. 3C). Following the pH shift, Δ*Rv3200c* exhibited significant membrane hyperpolarization compared to the wild type and complemented strains (Fig. 3A), and a more alkaline internal pH (Fig. 3B), resulting in a significantly higher PMF (Fig. 3C). Thus, loss of *Rv3200c* results in membrane hyperpolarization and impaired intracellular pH control.

**Figure 3.**
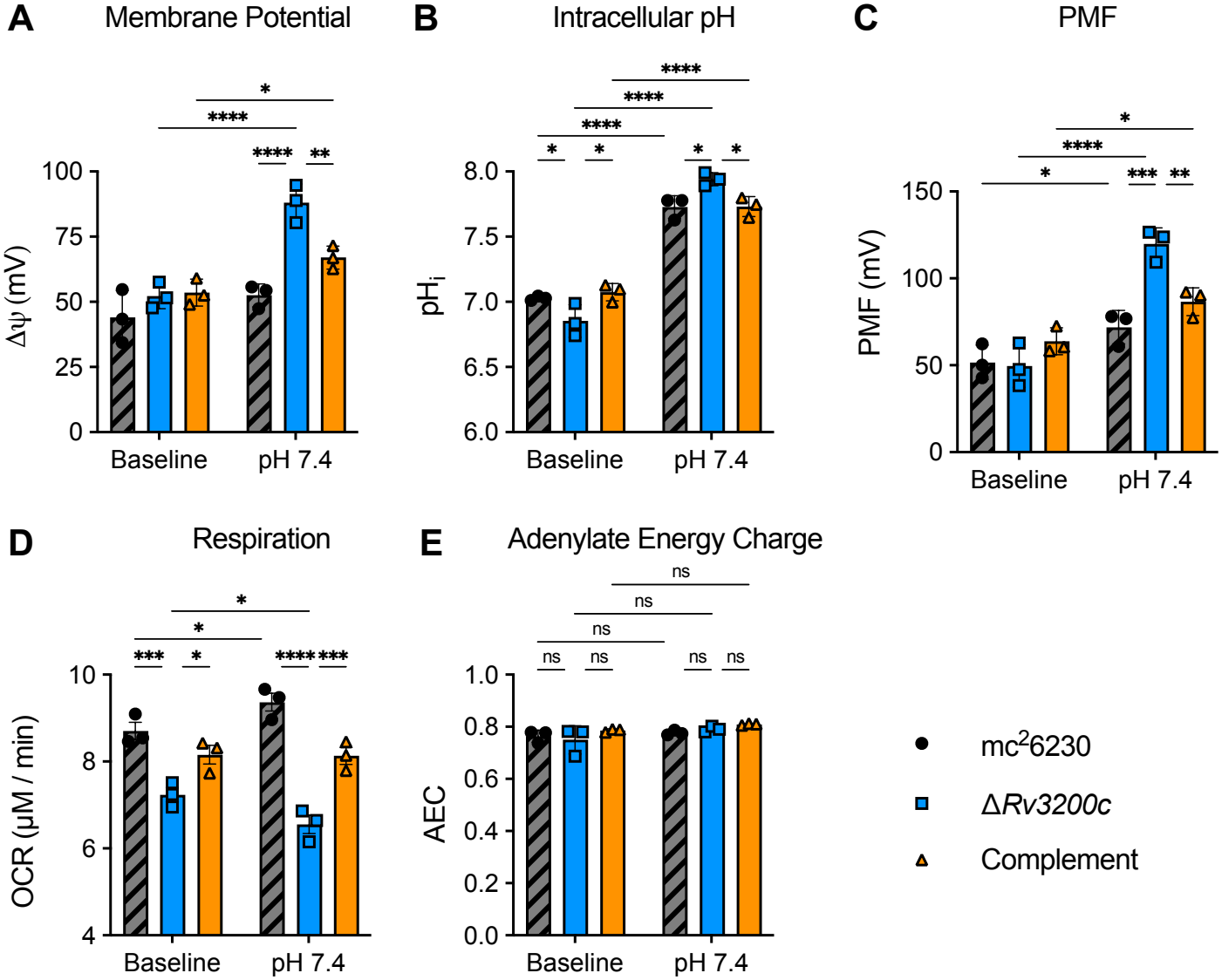
Loss of Rv3200c-mediated K^+^ uptake hyperpolarizes ΔΨ and impairs respiratory adaptation in response to pH 7.4. All bioenergetic measurements were taken before (baseline) and after (pH 7.4) a 20 minute incubation in 7H9 at pH 7.4. A) ΔΨ calculated by [^14^C]-TPP^+^ uptake using the Nernst equation. B) Intracellular pH (pH_i_) determined by [^14^C]methylamine uptake and the Henderson-Hasselbalch equation. C) PMF calculated from the data shown in A-B by ΔΨ + 59 × ΔpH. D) Oxygen consumption rate (OCR) measured by Oroboros O2k. Data in panels A-D are shown as means ± SD (n = 3) from one experiment that was repeated at least once with similar results. Two-way ANOVA with Šídák’s or Tukey’s multiple comparisons tests, with significant statistics shown for comparisons between Δ*Rv3200c* and wild type or the complement. *\*p < 0.05, **p < 0.01, ***p < 0.001, ****p < 0.0001*. E) Adenylate energy charge (AEC). Abundances of ATP, ADP, and AMP were measured by liquid chromatography-mass spectrometry (LC-MS). Adenylate energy charge (AEC) was calculated from concentrations interpolated from standard curves as described in Methods. Data are represented as means ± SD (n = 3) from one independent experiment. A two-way ANOVA with Dunnett’s multiple comparisons test revealed no significant differences. Strains for all panels were in a mc^2^6230 background. Associated data are shown in Figure S4.

Because hyperpolarization is associated with impaired respiratory function, we used an Oroboros O2k system to assess the oxygen consumption rate (OCR) under the same conditions. Δ*Rv3200c* exhibited a lower OCR than the wild type and complemented strains under all conditions tested (Fig. 3D). Of note, the wild type increased OCR following the shift to pH 7.4 while Δ*Rv3200c* failed to mount this response (Fig. 3D), which led us to ask whether Δ*Rv3200c* exhibited adenylate pool perturbations. Abundances of ATP, ADP, and AMP measured by liquid chromatography-mass spectrometry (LC-MS) resulted in variability across two independent experiments (Fig. S4), which may reflect differences in extraction efficiency or interconversion. However, despite the variability in individual adenylates, the adenylate energy charge remained remarkably stable between strains and across experiments (Fig. 3E, S4). These findings indicate that loss of *Rv3200c* disrupts membrane potential regulation and respiratory adaptation without substantially altering adenylate energy charge.

### Loss of Rv3200c reduces competitive fitness during mouse infection

To investigate the contribution of *Rv3200c* to virulence, we first performed single-strain infections of C57BL/6 mice with the wild type, Δ*Rv3200c*, and complemented strains. Δ*Rv3200c* established infection and grew comparably to the wild type in the lungs but exhibited a small reduction in splenic bacterial burden three weeks after infection (Fig. S5). Because single-strain infections may not resolve small fitness differences, we performed competitive infections to evaluate whether *Rv3200c* loss affects bacterial fitness (Fig. 4A). Following low-dose aerosol coinfection of C57BL/6 mice with equal proportions of wild type and Δ*Rv3200c*, the mutant was significantly underrepresented in both lungs and spleens 25 days post-infection, although complementation did not restore this phenotype in the lungs (Fig. 4B-C).

**Figure 4.**
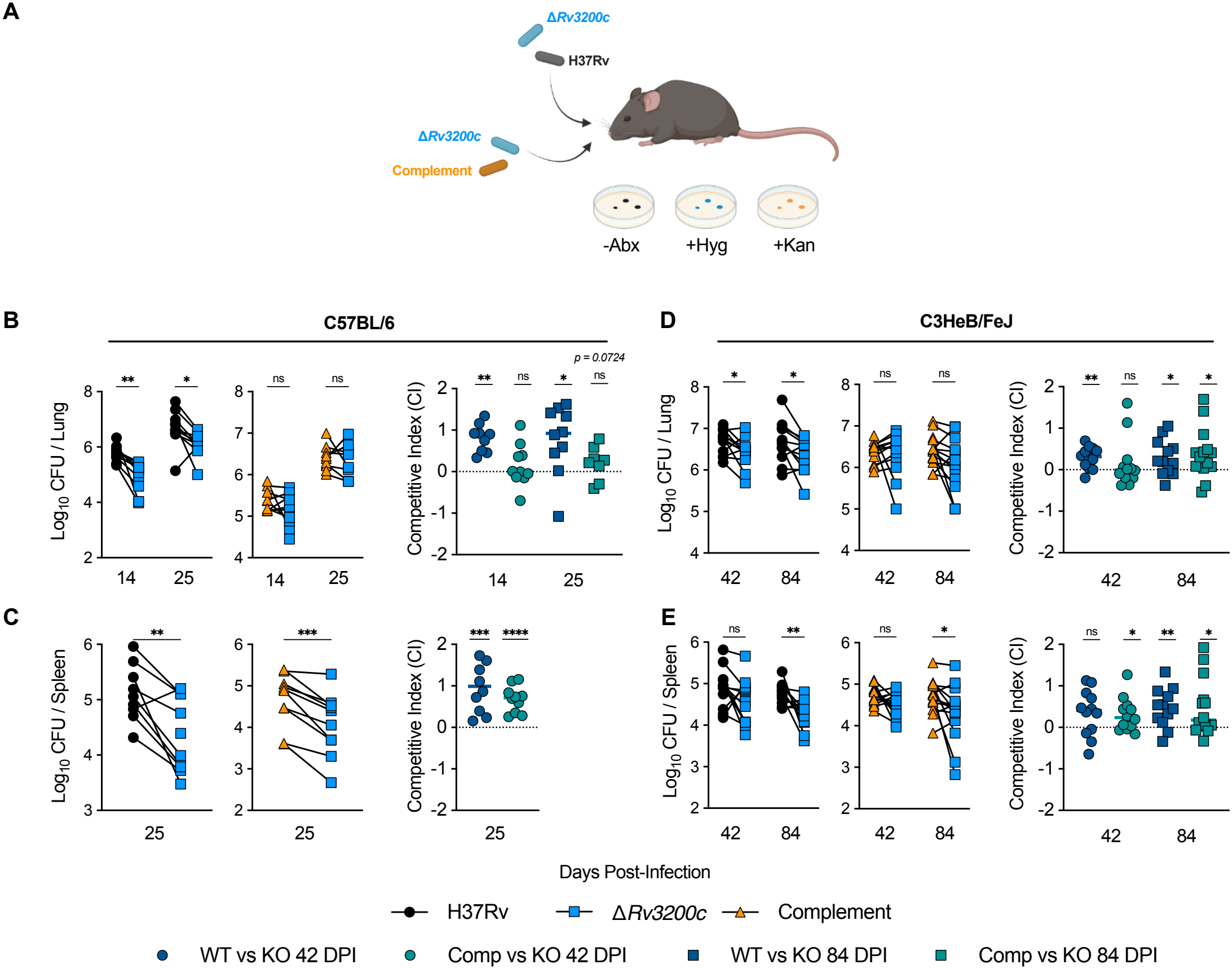
Rv3200c provides a fitness advantage during infection. A) Schematic of competitive infection experiment in which mice were co-infected with H37Rv (black) vs. Δ*Rv3200c* (blue) or Δ*Rv3200c* vs. the complement (orange) in a 1:1 ratio via aerosolization (2 × 10^7^ CFU / mL *Mtb* suspension in PBS + 0.05% tyloxapol and 0.004% antifoam). Bacterial burden was determined in lungs and spleens via colony forming units (CFUs). At each time point, organ homogenates from the same mice were differentially plated and populations were calculated by subtraction. If populations were calculated to be ≤ 0 CFUs, they were represented at the limit of detection. B-C) Bacterial burden and fitness in B) lungs and C) spleens of C57BL/6 mice. D-E) Bacterial burden and fitness in D) lungs and E) spleens of C3HeB/FeJ mice. Data are represented as paired log_10_-transformed CFUs and competitive index (CI), which was calculated using the ratio of strains in the pre-aerosol inoculum. Statistics for CFU data were done via a two-tailed paired t-test. *\*p < 0.05, **p < 0.01, ***p < 0.001, ****p < 0.0001*. Statistics for CIs were done via a one-sample t-test with a hypothetical value of 0 representing equal fitness between strains. Strains for panels B-E were in a virulent background (H37Rv). Additional data from mouse experiments are shown in Figure S5.

C3HeB/FeJ mice have been reported to develop caseous pulmonary lesions in which the pH of liquefied caseum has been reported to range from 7.0 to 7.4^3,4^. Therefore, we also assessed bacterial fitness in this mouse background. At 84 days post-infection, Δ*Rv3200c* again exhibited a competitive fitness disadvantage relative to the wild type in both lungs and spleens, with incomplete restoration upon genetic complementation in the lungs (Fig. 4D-E). Of note, we calculated a corresponding competitive index in which the difference in fitness between strains at a single time point was normalized to the ratio of strains in the pre-inoculum suspension, which indicates a competitive fitness disadvantage for Δ*Rv3200c* in lungs and spleens of C3HeB/FeJ mice 84 days post-infection (Fig. 4D-E). Although the *in vitro* pH-dependent phenotype provides a potential explanation for the reduced fitness of Δ*Rv3200c*, lesion pH was not measured in these animals.

### Loss of *Rv3200c* alters regrowth after delamanid exposure

Supplementary data from a transposon mutagenesis study associated *Rv3200c* disruption with increased sensitivity to the nitric-oxide donor DETA-NO^34^. We therefore hypothesized that Δ*Rv3200c* would exhibit increased sensitivity to the nitroimidazole drugs delamanid and pretomanid, which have been shown to induce nitrosative stress on *Mtb* cells^35,36^. The three strains had similar MIC values for both compounds (Fig. 5A). In a time-kill assay, killing was similar at day 7, but Δ*Rv3200c* exhibited reduced viability compared to wild type and the complement beginning at day 14 (Fig. 5B). Interestingly, we observed reduced regrowth of Δ*Rv3200c* cultures by day 21, whereas a time-kill assay with pretomanid did not reveal significant differences between strains (Fig. 5B). To explore the reduced regrowth with delamanid further, we recovered several colonies across the three strain backgrounds from two independent experiments and determined their mutation profiles (Table S2). All sequenced clones carried mutations in *ddn* or genes required for F_420_ biosynthesis and reduction (*fbiC, fbiA, fgd*), the canonical route to delamanid resistance^37^, with Δ*Rv3200c* clones from one experiment acquiring a large deletion (approximately 30 kb), which included *ddn*. Both *ddn* and F_420_ pathway mutations were found in all three strains, indicating that loss of *Rv3200c* does not alter the genetic route to delamanid resistance.

**Figure 5.**
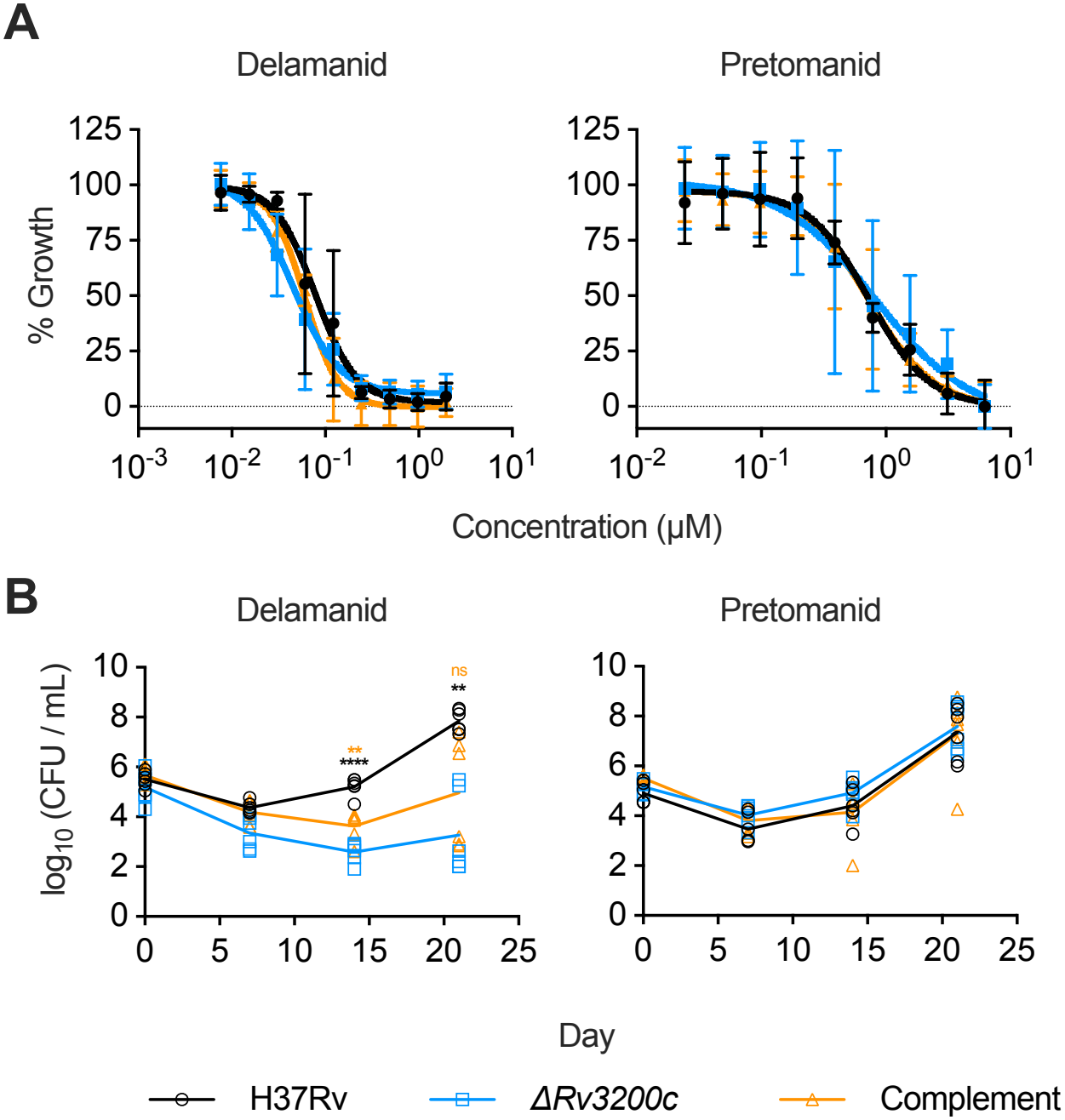
Loss of *Rv3200c* alters regrowth dynamics following delamanid exposure. A) MIC curves for delamanid and pretomanid. Growth was measured by OD_600_ and data are shown as percent growth, relative to the DMSO no-drug control. The horizontal dashed line indicates zero percent growth. Data are represented as means ± SD collated from two independent experiments (n = 4). B) Survival of *Mtb* strains in response to treatment with delamanid (1.0 µM) and pretomanid (15.8 µM) at approximately 20 × MIC_90_ for each drug. Data are represented as log_10_-transformed CFU / mL collated from two independent experiments (n = 6). Biological duplicates (n = 2) were used to determine starting CFU for one of the two experiments. Data are displayed as individual replicates with lines representing means. A two-way ANOVA with Šídák’s multiple comparisons test, with significant statistics shown for comparisons between Δ*Rv3200c* and wild type or the complement. *\*p < 0.05, **p < 0.01, ***p < 0.001, ****p < 0.0001*. Associated data are shown in Table S2 and Table S8.

## DISCUSSION

Maintaining membrane energetics requires balancing the chemical and electrical components of the protonmotive force (PMF), rather than simply maximizing membrane polarization. Our findings identify *Rv3200c*-dependent K^+^ homeostasis as an important component of this homeostasis in *Mtb,* particularly as extracellular pH increases and the transmembrane pH gradient (ΔpH) diminishes. Consistent with this, the Δ*Rv3200c* mutant exhibited increased susceptibility to ionophores that selectively dissipate ΔpH, but not ΔΨ. Loss of *Rv3200c* impaired growth under neutral to alkaline, K^+^-replete conditions, reduced intracellular K^+^ levels, caused membrane hyperpolarization, and prevented the respiratory adjustment observed in wild type bacteria following an increase in extracellular pH. Together, these findings support a model in which Rv3200c-mediated K^+^ homeostasis limits excessive membrane polarization as the relative contributions of ΔpH and ΔΨ to the PMF change.

A central and unexpected finding is that loss of *Rv3200c* causes hyperpolarization under mildly alkaline conditions. Despite maintaining a high membrane potential, Δ*Rv3200c* exhibited a reduced oxygen consumption rate and impaired growth, demonstrating that increased ΔΨ does not necessarily reflect improved bioenergetic function. Adenylate energy charge was similar across strains before and after an acute shift to pH 7.4, which could reflect a greater relative contribution of substrate-level phosphorylation to ATP production^38^, reduced ATP demand, or some combination of the two. Individual adenylate nucleotide abundances varied between experiments (Fig. S4), limiting conclusions about consistent differences in adenylate pool composition. The relative contributions of different ATP-producing pathways and the rates of adenylate turnover thus remain unresolved.

We propose that Rv3200c facilitates electrogenic K⁺ influx, thereby limiting excessive membrane polarization and alleviating the thermodynamic back pressure on respiratory proton translocation. In its absence, a hyperpolarized membrane (i.e. excessive ΔΨ) could increase the thermodynamic opposition to proton pumping, limiting respiratory activity^39^. While some bacteria can consume ATP to pump protons via ATPase activity, the mycobacterial F_1_F_0_ ATP synthase lacks this capability^40,41^, requiring alternative mechanisms for bioenergetic homeostasis. The accumulation of Na⁺ in Δ*Rv3200c* adds another dimension to this phenotype, suggesting the possibility of Na^+^-mediated charge compensation. Thus, hyperpolarization may represent a bioenergetic constraint rather than an energetic reserve. This distinction is particularly relevant in *Mtb*, where membrane energetics are central to physiology and represent established targets of antimycobacterial therapy^42^.

The physiological requirement for Rv3200c differs from the reported roles of its orthologues MchK and CglK, which have been reported to support growth under acidic conditions in *M. smegmatis* and *C. glutamicum*, respectively^21,22^. This difference suggests that related K⁺ channels may contribute to adaptation across distinct pH environments, potentially reflecting differences in channel regulation or the broader complement of ion transport systems. The predicted nucleotide-binding motif^43^ within the Rv3200c RCK domain (Fig. S1) raises the possibility that channel activity is coupled to cellular energy status, although this remains to be established. Within *Mtb*, Rv3200c also appears to fulfill a function distinct from other K⁺ transport systems. Whereas CeoBC contributes to cholesterol metabolism and host colonization without an apparent role in regulating membrane potential^19^, our findings implicate Rv3200c in the control of membrane potential and respiratory adaptation in actively growing cells at neutral to alkaline pH values. Furthermore, the reduced competitive fitness of Δ*Rv3200c* in both C57BL/6 and C3HeB/FeJ mice indicates that Rv3200c contributes to survival during infection. The reported neutral to mildly alkaline pH of liquefied caseum and necrotic lesions^3,4^ provides a plausible physiological setting in which this function could become important. However, the relationship between the *in vitro* pH-dependent phenotype and the *in vivo* fitness defect remains to be established.

Finally, *in vitro* time-kill assays showed more extensive killing and less frequent regrowth of Δ*Rv3200c* than the wild type and the complemented strains following delamanid treatment. As regrowth is driven by resistant mutants, the poorer regrowth of Δ*Rv3200c* may reflect a population bottleneck from greater killing by day 14 leading to fewer resistant mutants to seed regrowth. Isolates recovered from cultures that regrew after delamanid exposure included *ddn* and F_420_ pathway mutants in all three genetic backgrounds, indicating that loss of *Rv3200c* does not prevent the selection of delamanid resistance through the established *ddn*/F_420_ pathway. Whether loss of *Rv3200c* also alters the frequency of delamanid resistance remains unresolved, but these findings raise the possibility that inhibiting Rv3200c could enhance delamanid killing and limit subsequent regrowth.

Together, our findings support a model in which Rv3200c-dependent K⁺ homeostasis contributes to the dynamic regulation of membrane potential as environmental conditions alter the relative contributions of ΔpH and ΔΨ to the PMF. Rather than simply sustaining membrane energization, *Mtb* must prevent excessive membrane potential that may constrain respiratory activity and growth. These findings reveal a previously underappreciated role for K⁺ homeostasis in mycobacterial bioenergetics and suggest that the mechanisms regulating PMF partitioning represent potential vulnerabilities in a pathogen whose energy metabolism is already an established therapeutic target.

## MATERIALS & METHODS

### Bacterial strains, culture conditions, and reagents

The strains used in this study are listed in Supplementary Table 3. Briefly, *Mtb* strains were grown in Middlebrook 7H9 medium (Difco) supplemented with 10% (v/v) OADC enrichment (0.5 g oleic acid, 50 g bovine serum albumin, 20 g dextrose, 0.04 g catalase, 8.5 g sodium chloride in 1 L MilliQ water), 0.2% (v/v) glycerol, 0.05% (v/v) tyloxapol, and 0.1 mM sodium propionate to maintain PDIM biosynthesis^44^. This is referred to as standard 7H9 media. For 7H9 at pH 6.0, standard 7H9 was buffered with 100 mM MES and the pH was adjusted with NaOH. For 7H9 at pH 6.7 and pH 7.4, standard 7H9 was buffered with 100 mM MOPS and the pH was adjusted with NaOH. All pH measurements were done using a liquid-filled mercury-free pH / ATC epoxy body combination electrode (Fisher Scientific, MA, USA). K^+^-limiting medium was prepared by reconstituting 7H9 from its individual components, substituting monopotassium phosphate with monosodium phosphate in the 7H9 base recipe^27^. For agar plates, Middlebrook 7H10 solid agar supplemented with 0.5% glycerol, 1 mM sodium propionate, 0.06% sodium oleate, 5% albumin, 2% dextrose, 0.03% catalase, and 0.085% NaCl was used. When antibiotic selection was required, 40 µg / mL kanamycin or 75 µg / mL hygromycin B was added to liquid and solid media. All media used for culturing mc^2^6230 strains were supplemented with D-calcium pantothenate (24 µg / mL). Supplier information for medium components and supplements can be found in Table S4.

Typically, fresh starter cultures were inoculated from frozen seed stocks, subcultured once, and grown for four days to an optical density at 600 nm (OD_600_) of ∼0.8. For BSL2 strains, OD_600_ was measured using a GENESYS 140 spectrophotometer (Thermo Fisher Scientific, MA, USA). For BSL3 strains, OD_600_ was measured on a Biowave WPA CO8000 spectrophotometer (Biochrom Ltd., UK) and then converted using a calibration curve constructed against a Biomate 3 spectrophotometer (Thermo Fisher Scientific, MA, USA).

### Mutant generation and complementation

Deletion of *Rv3200c* was carried out via specialized transduction as previously described^26^. A single PDIM+ clone of H37Rv (AE1001)^45^ or mc^2^6230 (H37Rv ΔRD1 ΔpanCD)^25^ (AE1601)^44^ was used as the parental strain to generate Δ*Rv3200c*. Transductants were selected on 7H10 plates containing hygromycin (75 µg/mL) and the deletion was confirmed by PCR and whole-genome sequencing (WGS). Δ*Rv3200c* mutants were complemented using the native promoter of *Rv3200c* (300 bp upstream) in a pMV306 plasmid with the L5 integrase removed, alongside a suicide plasmid pYUB3003 containing the L5 integrase to integrate the complement at the L5 insertion site, as previously described^46^. All strains used for this study were screened with the VAN10-P vancomycin susceptibility assay to confirm PDIM+ status, as previously described^44^. Strains are summarized in Table S3.

### WGS and analysis

WGS was performed to confirm the expected gene deletions and screen for additional mutations in the knockout strains, and to identify resistance-associated mutations (Table S2, S8). Genomic DNA was isolated using a CTAB method as previously described^47^. Samples were sequenced at SeqCenter (Pittsburgh, PA, USA) using the Illumina DNA Prep kit on an Illumina NovaSeq X Plus or NovaSeq 6000 platform (2 × 151 bp paired-end reads). Data were analyzed using an adapted version of a previously described workflow^44^. Briefly, reads were trimmed with Trimmomatic (v0.39)^48^ and then mapped to the updated H37Rv reference genome (CP110619.1)^49^ using BWA-MEM (v0.7.17-r1188, https://github.com/lh3/bwa). Variants were called using Pilon (v1.23)^50^ with the following parameters: --variant --mindepth 10 --minqual 20 --minmq 50, and then annotated using SnpEff (v5.2c)^51^ with a custom database generated from the CP110619.1 annotation. Gene deletions were confirmed by visual inspection of read alignments in Geneious Prime (2027.0.1, Biomatters, New Zealand), which showed no reads mapping across the deleted regions. Scripts are available at https://github.com/cvmulholland/MtbShortReadWGS/.

### Computational modeling

The *Rv3200c* sequence was obtained from the updated H37Rv reference genome^49^ and the amino acid sequence was put into AlphaFold3^52^ to generate a predicted structure of an Rv3200c monomer. The amino acid sequence was input four times to generate a homotetramer. The predicted Rv3200c monomer was put into FoldSeek^53^, which generated a list of hits based on folding similarity. All parameters were set to default settings. InterPro was used to examine the domain architecture of Rv3200c^54,55^, which was represented in a schematic alongside the major domains in MthK (UniProt, #O27564).

### Growth experiments

*Mtb* strains were pre-cultured in standard 7H9 media until OD_600_ ∼ 0.8. Triplicate cultures were then inoculated at a calculated OD_600_ of 0.0033. For experiments comparing K^+^ concentrations in growth media, cultures were washed three times in K^+^-limiting media^27^ to remove K^+^ before inoculation in experimental media. Experimental cultures were then supplemented with KCl or choline chloride at stated concentrations.

### Minimum inhibitory concentration (MIC) assays

MICs were determined using the microbroth dilution method. Two-fold serial dilutions at 2 × final drug concentration were prepared in standard 7H9 or 7H9 at pH 6.0, 6.7, or 7.4 at a volume of 100 µL in the inner wells of flat-bottom 96-well plates. The outer wells were aliquoted with 200 µL PBS or media to prevent evaporative loss. Strains were pre-cultured in standard 7H9 to OD_600_ of ∼ 0.8 and then diluted to OD_600_ of 0.0066 in the media for the final experiment. 100 µL of the cell dilution was added to the plate to give a final OD_600_ of 0.0033 (∼10^6^ CFU). Plates were incubated with gentle shaking and bacterial growth was measured by OD after ten days unless otherwise specified. OD_600_ was measured on an FLUOstar Omega Microplate Reader (BMG LABTECH, NC, USA). Data were normalized to drug-free control wells and fit with non-linear regression in Prism (v 11.1.0) (GraphPad Software). MIC_90_ values were calculated from the curve fit.

### Cell lysate preparation for ICP-MS

*Mtb* strains were grown for four days in standard 7H9 until cultures reached mid-log phase. An equivalent of 3 mL culture at OD_600_ of 1 was pelleted and washed three times with deionized water + 0.05% tyloxapol. An aliquot of supernatant from the final wash (500 µL) was treated as a matched background sample to account for cation contaminants. Washed pellets were then resuspended in 500 µL of deionized water and transferred to 2 mL screw cap tubes containing approximately 250 µL of 0.1 mm zirconia / silica beads (BioSpec). Samples were homogenized using a Precellys Cryolys Evolution (Bertin Technologies) cooled to 0°C for three 20 sec cycles at 6800 rpm with a 30 sec pause between cycles. Samples were centrifuged and the extracts were filtered twice through a 0.22 µm Nylon Spin-X microcentrifuge filter (Corning). Samples were then dried on a SpeedVac^®^ Plus SC110A (Savant Instruments, Inc.) before ICP-MS analysis.

### ICP-MS analysis

ICP-MS analysis was performed at the Center for Metals in Biology and Medicine (New Mexico, USA) and the NM-INSPIRES Center (New Mexico, USA). Dried samples were quantified by ICP-MS (Agilent 7900, USA) coupled with SPS 4 autosampler. Acid digestion was performed in a heat block digester using 0.15 mL 70% trace metal grade nitric acid (Aristar Plus grade, BDH). Samples were heated gradually (ramp and hold) to 110°C for 1 hour. After digestion, the samples were normalized to a 2.5 mL total volume with 18M-Ω water prior to ICP-MS analysis. The ICP-MS instrument was optimized using multi-element tuning solution over a wide range of masses and calibrated using single element tungsten standards. All measurements were conducted in triplicates and in He mode. All solutions were made with 2% nitric acid to match the standards matrix. The system was calibrated with a blank and five standards, and samples were analyzed including quality control samples for data validation and verification. In addition, each experimental sample batch included a Continuing Calibration Verification quality control sample that was analyzed after every ten samples to further validate the calibration and instrument stability. The settings of the Agilent 7900 ICP-MS are listed in supplementary table 7.

### Protonmotive force (PMF) measurements

The electrical potential across the cell membrane (ΔΨ) was determined as previously described^13,56^. *Mtb* cells were grown to mid-log phase and incubated with [^14^C]methyltriphenylphosphonium (TPP^+^) (5 µM final concentration) for 10 min at 37°C. Cultures were centrifuged through 0.35 mL silicon oil (BDH Laboratory Supplies) in 1.5 mL microcentrifuge tubes (13,000 g, 5 min, 22°C) and 20 µL samples of supernatant were removed. The tubes and contents were frozen (-20°C) and cell pellets were removed with dog nail clippers. Supernatant and cell pellets were dissolved in scintillation fluid and counted. The silicon oil mix used in this study was a 40% mixture of phthalic acid bis(2-ethylhexyl ester) and 60% silicone oil (40% part mixture of DC200/200 silicone oil and 60% DC 550). Silicone oils were left overnight at room temperature to equilibrate. ΔΨ was calculated from the uptake of [^14^C]TPP^+^ according to the Nernst relationship. Nonspecific TPP^+^ binding was estimated from cells that had been treated with valinomycin and nigericin (10 µM each) for 25 min. The ΔpH was determined from the distribution of [^14^C]methylamine using the Henderson-Hasselbalch equation and ZΔpH was calculated as 59 mV x ΔpH.

### Oxygen consumption rate measurements

Oxygen consumption rates were determined by measuring oxygen concentration using Oroboros O2k system (Oroboros instruments, Austria). Briefly, cultures were grown to OD600 ∼ 0.6 and an equivalent of 3 mL of culture at OD600 of 1 was pelleted by centrifugation (3500 rpm). Each cell pellet was then resuspended in 3 mL of fresh, pre-warmed media (37°C) and then 2 mL transferred into each chamber of the Oroboros. The cultures were left to equilibrate for approximately 5-10 minutes. Each chamber was then closed and the oxygen consumption was measured for approximately 10 minutes to determine the oxygen consumption rate.

### Measurement of ATP, ADP, and AMP

*Mtb* strains were cultured in roller bottles to mid-log phase. An equivalent of 3 mL at OD_600_ of 1 was rapidly filtered on 0.45 µm Durapore PVDF membrane filters (Millipore Sigma) using a vacuum manifold (Millipore Sigma). Cultures were quenched by placing the filter paper in 1 mL of extraction solvent containing 20:40:40 (v / v / v) water / acetonitrile / methanol with approximately 500 µL of 0.1 mm zirconia / silica beads (BioSpec) at -20°C. Samples were homogenized using a Precellys Cryolys Evolution (Bertin Technologies) cooled to 0°C for three 20 sec cycles at 6800 rpm with a 30 sec pause between cycles. Adenylate abundances were quantified using an Agilent 1290 Infinity II liquid chromatography (LC) system coupled with an Agilent 6545 quadrupole time-of-flight (QTOF) mass spectrometer (MS) equipped with a Dual Agilent Jet Stream Electrospray Ionization (Dual AJS ESI) source operated in negative mode as previously described^44^. Data analyses were performed using the Agilent MassHunter Qualitative (v.10.0) and Quantitative Analysis Software (v.10.1). Metabolite identification was based on mass-retention times determined using chemical standards (Table S4). Metabolites were quantified using a mass tolerance of 20 ppm with manual curation of peak areas where necessary and the area under the curve (AUC) was determined. AUCs for ATP, ADP, and AMP were log_10_-transformed and interpolated to respective standard curves to calculate concentrations in nM. Adenylate energy charge (AEC) was then calculated from nM concentrations as ([ATP]+0.5*[ADP])/([ATP]+[ADP]+[AMP]), as previously described^57^.

### Time-kill assays

*Mtb* strains were pre-cultured to an OD_600_ of ∼0.8. Cells were then inoculated at a starting density of 0.0033 (∼10^6^ CFU) in inkwells containing either 1.0 µM delamanid, 15.8 µM pretomanid (approximately 20 × MIC_90_). Cells were then plated at various time points onto 7H10 and incubated at 37˚C for 3 weeks before counting.

### Mouse experiments

Mouse experiments were performed in accordance with National Institutes of Health guidelines following the recommendations in the Guide for Care and Use of Laboratory Animals. The protocol used in this study was approved by the Institutional Animal Care and Use Committee of Albert Einstein College of Medicine (Protocol #00001445). Female C57BL/6 (Jackson Laboratory) or C3HeB/FeJ (Jackson Laboratory) mice were infected with H37Rv, Δ*Rv3200c*, or complement via the aerosol route using 2 × 10^7^ CFU / mL *Mtb* suspension in PBS + 0.05% tyloxapol and 0.004% antifoam. Mice were sacrificed at several timepoints after *Mtb* aerosolization and bacterial burden of lungs and spleens were determined by plating tissue homogenates.

## DATA AVAILABILITY

WGS data have been deposited in the NCBI Sequence Read Archive (SRA) under the BioProject accession number PRJNA1568076. A complete list of strains sequenced in this study and SRA accession numbers are given in Table S8.

## AUTHOR CONTRIBUTIONS

A.M.C, C.V.M., and M.B. designed research; A.M.C, C.Y.C., M.C., and J.C. performed research; A.M.C., C.V.M., C.Y.C., G.C., and M.B. analyzed data; and A.M.C, C.V.M., T.J.W., G.C., and M.B. wrote the paper.

## ACKNOWLEDGEMENTS

We thank the laboratory of William R. Jacobs Jr for gifting the *Rv3200c* bacteriophage; Saranathan Rajagopalan for the pYUB3003 plasmid; Bing Chen and John Kim for assistance with animal experiments; Rui Liu at the Center for Metals in Biology and Medicine (CMBM) and NM-INSPIRES Center (funded by NIH #P20 GM130422 and #P30 ES032755, respectively) for ICP-MS analysis; and Shumin Tan’s laboratory for scientific input. The authors acknowledge the use of generative AI tools (ChatGPT, OpenAI, and Claude, Anthropic) for editorial assistance, grammar review, wording suggestions, and formatting feedback. AI (Claude, Anthropic) was used to review and improve WGS analysis scripts; all changes were manually reviewed and tested by the authors. All scientific content, interpretation, analysis, and final writing decisions were performed by the authors. The authors acknowledge support from the following NIH grants: T32AI070117, F30AI194700-01, and T32GM149364 for A.M.C., and R01 AI139465, R01 AI175972, the Potts Memorial Foundation, and Albert Einstein College of Medicine internal funding for C.V.M., C.Y.C., T.J.W., M.C., and M.B.

