## Supplemental Information for "Potassium homeostasis modulates protonmotive force partitioning in *Mycobacterium tuberculosis*"

### Table of Contents



| **Supplementary Figures** | |
| --- | --- |
| Supplementary Fig. 1 | Computational evidence supporting Rv3200c’s annotation as a $K^+$ channel |
| Supplementary Fig. 2 | Additional growth data |
| Supplementary Fig. 3 | Additional ICP-MS data |
| Supplementary Fig. 4 | Additional adenylate data |
| Supplementary Fig. 5 | Additional mouse data |

| **Supplementary Tables** | |
| --- | --- |
| Table S1 | $MIC_{90}$ and 95% confidence intervals for ionophores |
| Table S2 | Mutations in spontaneous delamanid-resistant mutants |
| Table S3 | *Mtb* strains included in this study |
| Table S4 | Culture media reagents, supplements, and LC-MS standards used in this study |
| Table S5 | Primers used in this study |
| Table S6 | Inhibitors used in this study |
| Table S7 | Settings for 7900 ICP-MS |
| Table S8 | Whole genome sequencing accession numbers |

**Supplementary References**

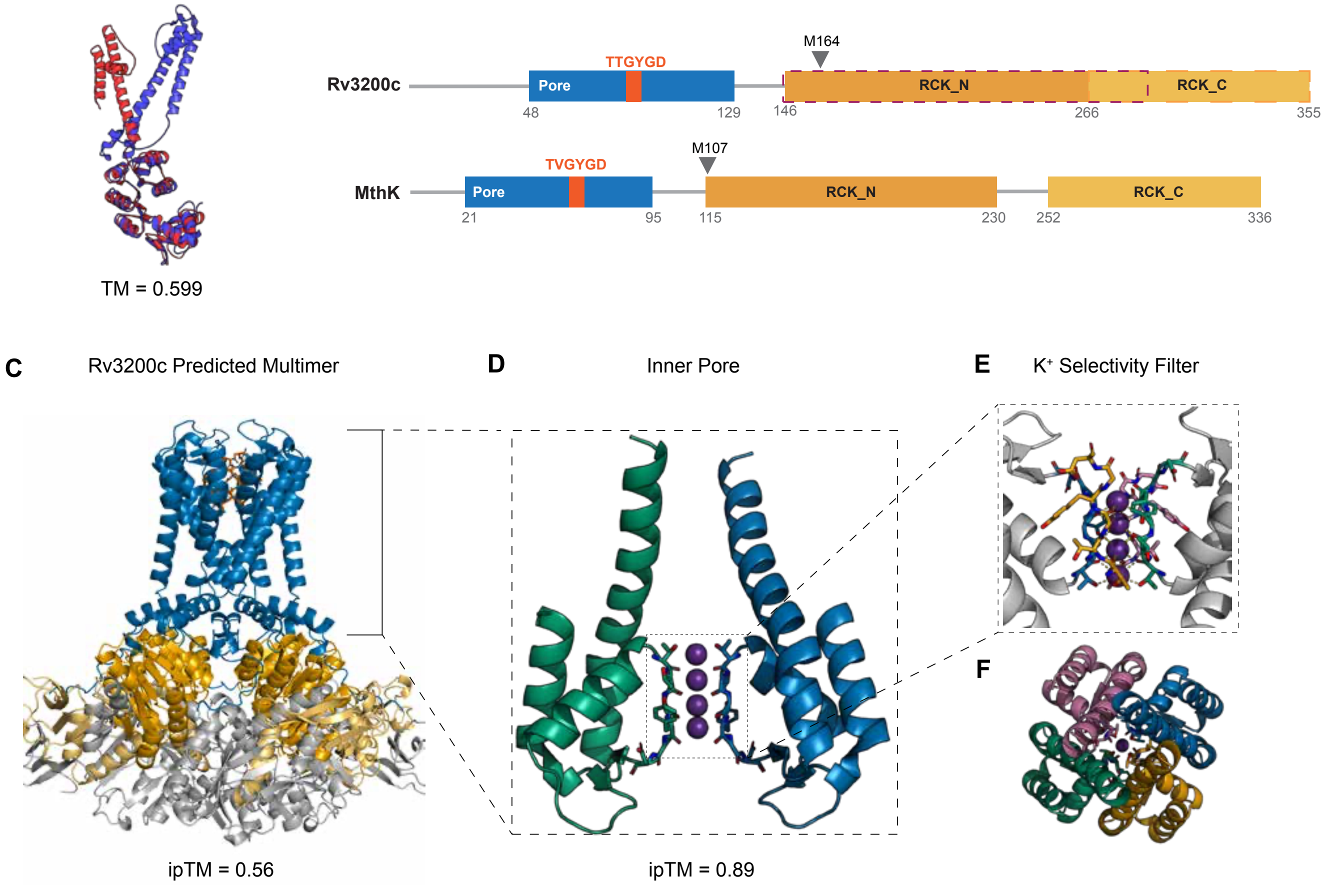


**Figure S1. Rv3200c is a putative MthK-like $K^+$ channel.** A) Structural alignment of Rv3200c AlphaFold3 predicted structure (blue) with top FoldSeek hit MthK (red) (PDB#8DJB) (TM = 0.599, RMSD 11.03). B) Domain architecture of Rv3200c compared with that of MthK, modeled after InterPro results or UniProt information (#O27564) respectively[1,2]. Rv3200c has an N-terminal $K^+$ channel pore domain (blue; residues 48-129) containing the selectivity filter (orange; residues 88-93, TTGYGD), followed by a cytoplasmic RCK domain (yellow; RCK_N, residues 146-266). An NAD(P)-binding Rossman-fold domain is highlighted by a magenta dashed outline (residues 145-289). The C-terminal RCK domain of Rv3200c (dashed orange outline) was assigned given structural similarity to MthK, but InterPro did not assign an RCK_C domain for Rv3200c. Triangles mark putative internal translation start sites (M160 in Rv3200c, M107 in MthK). C) AlphaFold 3 model of full-length Rv3200c, modeled as four full-length subunits plus four additional copies of the RCK domain (residues 164-355). The RCK copies were included by analogy with MthK, whose gating ring contains four RCK domains encoded from an internal start site. Colors are matched with that in (B) with the soluble RCK domains in gray. Individual domains were predicted with high confidence, and lower confidence was confined to the linker between the pore and RCK domain (ipTM 0.56; Fig S1). The model illustrates the predicted overall architecture. The pore domain is enlarged in (D). D) Side view of the AlphaFold3 model of the Rv3200c pore region (residues 48-129), predicted as a tetramer with four $K^+$ ions as purple spheres (ipTM 0.89). Front and back subunits were removed for clarity. E) Close-up of $K^+$ selectivity filter from (D). Filter residues are shown as sticks, with backbone carbonyl oxygens (red) lining the ion pathway. F) The pore tetramer viewed from the extracellular side, showing the four subunits arranged around a central pore. Structural figures were visualized and prepared in PyMOL (v.3.1.6.1) and this figure was made in Adobe Illustrator.

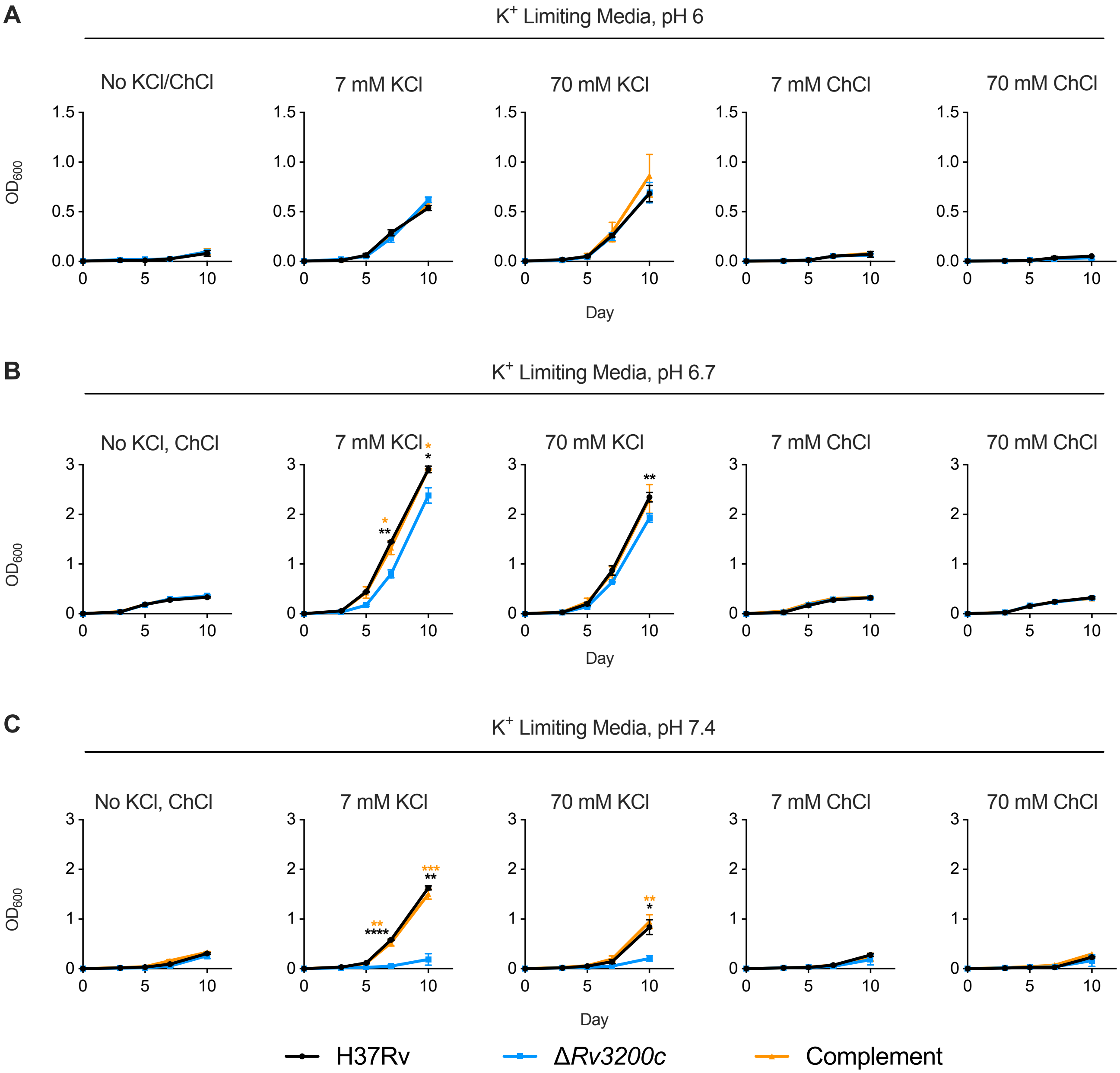


**Figure S2. Extended growth data.** Growth of *Mtb* strains at A) pH 6.0, B) pH 6.7, and C) pH 7.4 across a range of KCl and choline chloride (ChCl) concentrations. Growth was measured by $OD_{600}$ over time. Data in all panels are shown as means ± SD (n = 3 biological replicates) from one experiment that was repeated at least once with similar results. A two-way ANOVA with Dunnett’s multiple comparisons test was used, with significant statistics shown for select comparisons between Δ*Rv3200c* and wild type (black) or the complement (orange). *$p < 0.05$, **$p < 0.01$, ***$p < 0.001$, ****$p < 0.0001$. Strains for these experiments were in a virulent background (H37Rv).

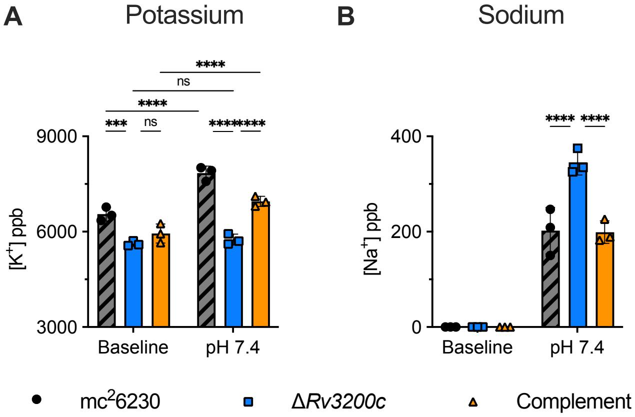


**Figure S3. Extended inductively coupled plasma mass spectrometry data.** Measurements of A) $K^+$ and B) $Na^+$ of *Mtb* cell lysates before and after an acute shift to 7H9 at pH 7.4. Data represent means ± SD (n = 3 replicate extractions from a single culture) from an independent experiment to that shown in Figure 1E-F. A two-way ANOVA with Tukey’s multiple comparisons test, with significant statistics shown. $*p < 0.05$, $**p < 0.01$, $***p < 0.001$, $****p < 0.0001$. Strains for this experiment were in an avirulent background (mc$^2$6230).

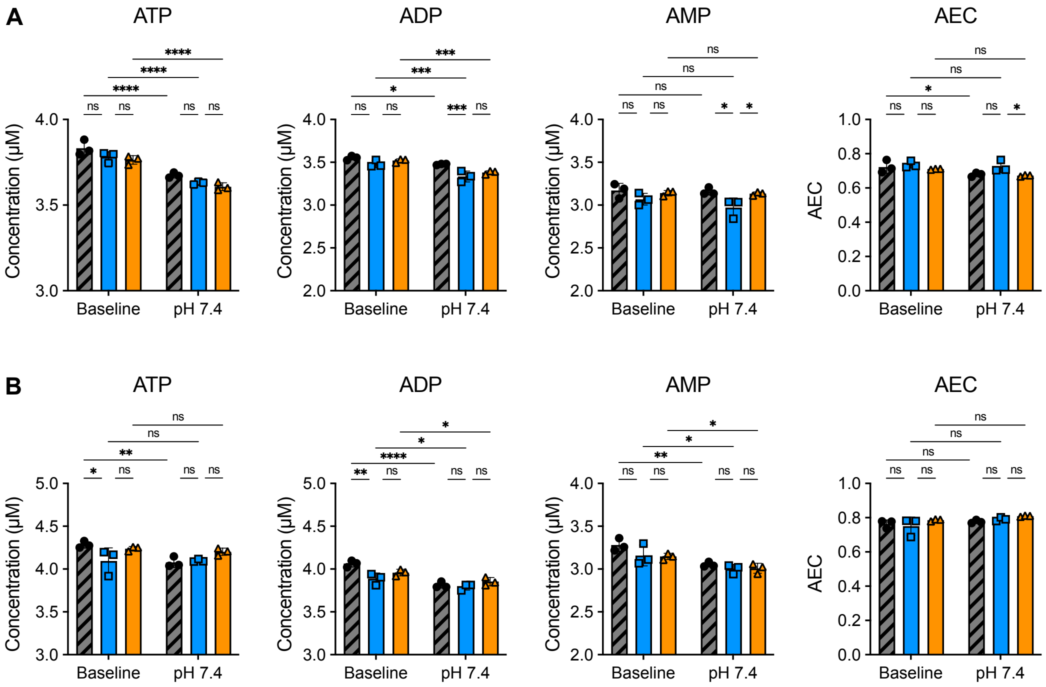


**Figure S4. Extended data on adenylate pool composition.** A-B) Abundance ATP, ADP, AMP, and calculated adenylate energy charge (AEC) before and after a shift to pH 7.4 for two independent experiments (A-B). Abundances of ATP, ADP, and AMP were measured by liquid chromatography mass spectrometry (LC-MS) and quantified by areas under the curve (AUCs) as described in Methods. AUCs interpolated on a standard curve for each metabolite. Adenylate abundance is represented in µM and adenylate energy charge (AEC) was calculated from concentrations interpolated from standard curves as described in Methods. Data shown represent means ± SD for two independent experiments: panel A represents technical replicates (n = 3) and panel B represents biological replicates (n = 3). The data in panel B are from the experiment shown in Figure 3E. *Mtb* strains for these studies were in a $mc^26230$ background. Statistics were done via a two-way ANOVA with Tukey’s multiple comparisons test with significant statistics shown. $*p < 0.05$, $**p < 0.01$, $***p < 0.001$, $****p < 0.0001$.

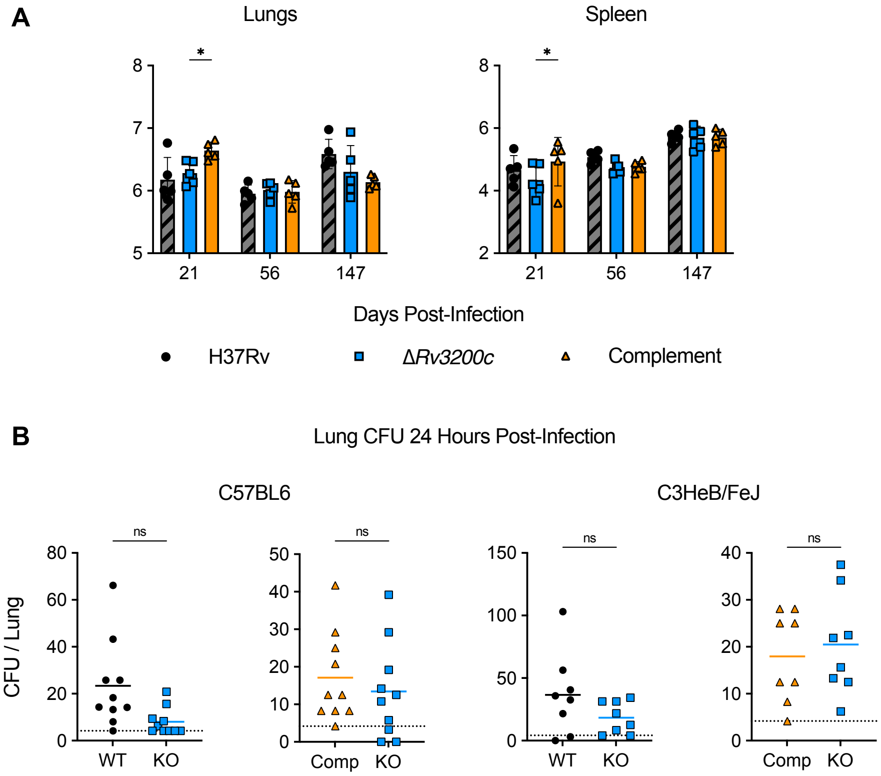


**Figure S5. Extended mouse data.** A) Single strain infection in C57BL/6 mice. Statistics were done via a two-way ANOVA with Dunnett’s multiple comparisons test. $*p < 0.05$, $**p < 0.01$, $***p < 0.001$, $****p < 0.0001$. B) CFU in lungs of mice 24 hours post infection. No significant differences were detected with a Wilcoxon matched-pairs signed rank test.

**Supplementary Table 1. $MIC_{90}$ values for ionophores.** $MIC_{90}$ values and 95% confidence intervals (CI) for monensin (MON), nigericin (NGC), and valinomycin (VAL) in standard 7H9 and 7H9 at pH 7.4. ND = Not determined by GraphPad Prism.

| | | $MIC_{90}$ | | | 95% CI | | |
|---|---|---|---|---|---|---|---|
| | | H37Rv | Δ*Rv3200c* | Complement | H37Rv | Δ*Rv3200c* | Complement |
| Standard 7H9 | MON | 13.88 | 4.703 | 11.90 | 9.471-23.74 | ND-6.479 | 7.990-20.53 |
| | NGC | 4.529 | 0.7326 | 3.410 | 3.764-5.607 | 0.5092-0.9120 | 2.756-4.383 |
| | VAL | 7.007 | 6.860 | 6.601 | 4.212-14.73 | 4.428-12.71 | 4.136-12.90 |
| 7H9 pH 7.4 | MON | 9.432 | 2.082 | 8.997 | 5.880-17.03 | 1.285-3.918 | 5.729-16.89 |
| | NGC | 2.029 | 0.1949 | 1.670 | ND-5.533 | ND-0.3382 | 1.213-2.269 |
| | VAL | 41.87 | 41.32 | 48.42 | 25.56-103.0 | ND-1194 | 26.60-219.0 |

**Supplementary Table 2 | Mutations in spontaneous $DLM^R$ mutants from nitroimidazole killing assays.** Genomic positions and amino acid changes refer to the updated H37Rv reference genome (CP110619.1), with genes reported by their corresponding Rv numbers. Colonies #1-6 and #7-12 were isolated from two independent experiments.

| Strain | Mutations |
| --- | --- |
| H37Rv AE1001 $DLM^R$ col1 | *ddn/Rv3547* Lys104fs; *PE_PGRS41/Rv2396* Ala135fs |
| H37Rv AE1001 $DLM^R$ col2 | *ddn/Rv3547* Lys104fs; *PE_PGRS41/Rv2396* Ala135fs |
| H37Rv AE1001 $DLM^R$ col3 | *ddn/Rv3547* Lys104fs; *PE_PGRS41/Rv2396* Ala135fs |
| H37Rv AE1001 $DLM^R$ col7 | *fbiC/Rv1173* Tyr752*; *PE_PGRS41/Rv2396* Ala135fs; *Rv2898c* Ala51Val; *Rv3693* Ala211Thr |
| H37Rv AE1001 $DLM^R$ col8 | *fbiC/Rv1173* Tyr752*; *PE_PGRS41/Rv2396* Ala135fs; *Rv3693* Ala211Thr |
| H37Rv AE1001 $DLM^R$ col9 | *fbiC/Rv1173* Tyr752*; *PE_PGRS27/Rv1450c* Ala829fs; *PE_PGRS41/Rv2396* Ala135fs; Rv3693 Ala211Thr |
| H37Rv AE1001 ΔRv3200c $DLM^R$ col1 | *fbiA/Rv3261* Tyr176* |
| H37Rv AE1001 ΔRv3200c $DLM^R$ col2 | *fgd/Rv0407* Ser135fs; *Rv2012*† Val63Leu |
| H37Rv AE1001 ΔRv3200c $DLM^R$ col4 | *fbiA/Rv3261* Tyr176* |
| H37Rv AE1001 ΔRv3200c $DLM^R$ col5 | *fgd/Rv0407* Ser135fs; *Rv2012*† Val63Leu |
| H37Rv AE1001 ΔRv3200c $DLM^R$ col6 | *fgd/Rv0407* Ser135fs; *Rv2012*† Val63Leu |
| H37Rv AE1001 ΔRv3200c $DLM^R$ col7 | Δ*Rv3522-Rv3549c* (30,303 bp; 3,965,166-3,995,468)‡ |
| H37Rv AE1001 ΔRv3200c $DLM^R$ col8 | Δ*Rv3522-Rv3549c* (30,303 bp; 3,965,166-3,995,468)‡ |
| H37Rv AE1001 ΔRv3200c $DLM^R$ col9 | Δ*Rv3522-Rv3549c* (30,303 bp; 3,965,166-3,995,468)‡ |
| H37Rv AE1001 ΔRv3200c $DLM^R$ col11 | Δ*Rv3522-Rv3549c* (30,303 bp; 3,965,166-3,995,468)‡ |
| H37Rv AE1001 ΔRv3200c $DLM^R$ col12 | Δ*Rv3522-Rv3549c* (30,303 bp; 3,965,166-3,995,468)‡ |
| H37Rv AE1001 ΔRv3200c::comp $DLM^R$ col1 | *ddn/Rv3547* Trp88Arg |
| H37Rv AE1001 ΔRv3200c::comp $DLM^R$ col2 | *ddn/Rv3547* Trp88Arg |
| H37Rv AE1001 ΔRv3200c::comp $DLM^R$ col3 | *ddn/Rv3547* Trp88Arg |
| H37Rv AE1001 ΔRv3200c::comp $DLM^R$ col7 | *fgd/Rv0407* Gly49fs |
| H37Rv AE1001 ΔRv3200c::comp $DLM^R$ col8 | *fgd/Rv0407* Gly49fs |
| H37Rv AE1001 ΔRv3200c::comp $DLM^R$ col9 | *fgd/Rv0407* Gly49fs |

†The start of *Rv2012* (locus tag M7V54_RS10635) is annotated 60 bp downstream in the updated H37Rv reference genome (CP110619.1) compared with the original H37Rv annotation (NC_000962.3).

‡The deleted region includes *ddn/Rv3547*

**Supplementary Table 3 | *Mtb* strains included in this study.**

| Strain Name | Genotype | Source / Construction |
| --- | --- | --- |
| $mc^2$6230 (AE1601)† | H37Rv ΔRD1 ΔpanCD | Sambanamurthy et al. (2006)[4]<br>Mulholland et al. (2024)[3] |
| $mc^2$6230 Δ*Rv3200c*† | Δ*Rv3200c* $hyg^R$ | This study |
| Complement† | $mc^2$6230 AE1601 Δ*Rv3200c*::*Rv3200c* $hyg^R$ $kan^R$ | This study |
| H37Rv (AE1001)‡ | H37Rv | Mulholland et al. (2026)[5] |
| H37Rv Δ*Rv3200c*‡ | H37Rv Δ*Rv3200c* $hyg^R$ | This study |
| Complement‡ | H37Rv Δ*Rv3200c*::*Rv3200c* $hyg^R$ $kan^R$ | This study |

†Avirulent *Mtb* strains, Biosafety level 2
‡Virulent *Mtb* strains, Biosafety level 3

**Supplementary Table 4 | Culture media reagents, supplements, and LC-MS standards used in this study.**

| Name | Catalog # | Supplier |
| --- | --- | --- |
| Middlebrook 7H9 | 271310 | BD Difco |
| Middlebrook 7H10 | 262710 | BD Difco |
| Glycerol | G33 | Fisher Chemical |
| Dextrose (D-glucose) | D16 | Fisher Chemical |
| Tyloxapol | T8761 | Sigma-Aldrich |
| Sodium oleate | 11-1280 | Strem Chemicals |
| Bovine serum albumin fraction V | A-420-1 | GoldBio |
| Catalase | C1345 | Sigma-Aldrich |
| D-Calcium pantothenate | 243305000 | Acros Organics |
| Hygromycin B | 10687010 | Invitrogen |
| Kanamycin | BP906 | Fisher BioReagents |
| Sodium propionate | P1880 | Sigma-Aldrich |
| MOPS | M3183-100G | Sigma-Aldrich |
| MES | M3671-50G | Sigma-Aldrich |
| NaOH | BP359-500 | Fisher BioReagents |
| Ammonium sulfate | A4418-100G | Sigma-Aldrich |
| L-glutamate | G1251-100G | Sigma-Aldrich |
| Sodium citrate dihydrate | 567446-100GM | Sigma-Aldrich |
| Pyridoxine | P5669-5G | Sigma-Aldrich |
| Biotin | B4639-500G | Sigma-Aldrich |
| Disodium phosphate | S374-3 | Fisher Scientific |
| Monosodium phosphate | S3139-250G | Sigma-Aldrich |
| Ferric ammonium citrate | F5879-100G | Sigma-Aldrich |
| Magnesium sulfate | M65-500 | Fisher Scientific |
| Calcium chloride | 193819 | MP Biomedicals |
| Zinc sulfate | Z0251-100G | Sigma-Aldrich |
| Copper sulfate | C7631 | Sigma-Aldrich |
| ATP | A7699-1G | Sigma-Aldrich |
| ADP | A2754-1G | Sigma-Aldrich |
| AMP | 102791000 | Acros Organics / Thermo Fisher |

**Supplementary Table 5 | Primers used in this study.**

| Primer Name | Sequence |
| --- | --- |
| 88_Rv3200c_vec_GA_F | cgacacaaatggtaaccacgACGTTGTGTCTCCAGCTGCAG |
| 89_Rv3200c_vec_GA_R | tcgccaggtggggcgctagTCGGTCGTTCGGCTGCGGCG |
| 90_Rv3200c_ins_GA_F | CGCCGCAGCCGAACGACCGActagcgccccacctggcga |
| 91_Rv3200c_ins_GA_R | CTGCAGCTGGAGACACAACGTcgtggttaccatttgtgtcg |
| 113_p3040_comp_F | aaccgtattaccgccttt |
| 114_Rv3200c_comp/wt_F | acatcctcggtgcgt |
| 115_Rv3200c_comp_R | acagcgtcaccgcag |

**Supplementary Table 6 | Inhibitors used in this study.**

| Name | Abbreviation | Catalog # | Supplier |
|---|---|---|---|
| Delamanid | DLM | HY-10846 | MedChemExpress |
| Monensin sodium salt | MON | J61669.03 | Thermo Scientific Chemicals |
| Nigericin sodium salt | NGC | 4312 | Tocris Biosciences |
| Pretomanid | PMD | HY-10844 | MedChemExpress |
| Valinomycin | VAL | 3373 | Tocris Biosciences |
| Vancomycin hydrochloride | VAN | J62790 | Alfa Aesar |

**Supplementary Table 7 | Settings for 7900 ICP-MS.**

| Parameter | Value |
| --- | --- |
| RF power | 1550 V |
| Nebulizer gas | 1.09 L/min |
| Nebulizer pump | 0.1 rps |
| Sample depth | 10 mm |
| S/C temp | 2°C |
| Nebulizer type | MicroMist |
| Replicates | 3 |

**Supplementary Table 8 | Whole genome sequencing accession numbers.** Sequencing data have been deposited under BioProject accession PRJNA1568076.

| Strain | BioSample accession | SRA accession number(s) |
| --- | --- | --- |
| $mc^2$6230 AE1601 | SAMN35027541 | SRR24495990† |
| $mc^2$6230 AE1601 ΔRv3200c | SAMN65772285 | SRR41984985 |
| H37Rv AE1001 | SAMN65772286 | SRR41984984 |
| H37Rv AE1001 ΔRv3200c | SAMN65772287 | SRR41984983 |
| H37Rv AE1001 $DLM^R$ col1 | SAMN65772288 | SRR41984982 |
| H37Rv AE1001 $DLM^R$ col2 | SAMN65772289 | SRR41984981 |
| H37Rv AE1001 $DLM^R$ col3 | SAMN65772290 | SRR41984980 |
| H37Rv AE1001 $DLM^R$ col7 | SAMN66227842 | SRR42373491 |
| H37Rv AE1001 $DLM^R$ col8 | SAMN66227843 | SRR42373490 |
| H37Rv AE1001 $DLM^R$ col9 | SAMN66227844 | SRR42373483 |
| H37Rv AE1001 ΔRv3200c $DLM^R$ col1 | SAMN65772291 | SRR41984979 |
| H37Rv AE1001 ΔRv3200c $DLM^R$ col2 | SAMN65772292 | SRR41984978 |
| H37Rv AE1001 ΔRv3200c $DLM^R$ col4 | SAMN65772293 | SRR41984977 |
| H37Rv AE1001 ΔRv3200c $DLM^R$ col5 | SAMN66227845 | SRR42373482 |
| H37Rv AE1001 ΔRv3200c $DLM^R$ col6 | SAMN66227846 | SRR42373481 |
| H37Rv AE1001 ΔRv3200c $DLM^R$ col7 | SAMN66227847 | SRR42373480 |
| H37Rv AE1001 ΔRv3200c $DLM^R$ col8 | SAMN66227848 | SRR42373479 |
| H37Rv AE1001 ΔRv3200c $DLM^R$ col9 | SAMN66227849 | SRR42373478 |
| H37Rv AE1001 ΔRv3200c $DLM^R$ col11 | SAMN66227850 | SRR42373477 |
| H37Rv AE1001 ΔRv3200c $DLM^R$ col12 | SAMN66227851 | SRR42373476 |
| H37Rv AE1001 ΔRv3200c::comp $DLM^R$ col1 | SAMN66227852 | SRR42373489 |
| H37Rv AE1001 ΔRv3200c::comp $DLM^R$ col2 | SAMN66227853 | SRR42373488 |
| H37Rv AE1001 ΔRv3200c::comp $DLM^R$ col3 | SAMN66227854 | SRR42373487 |
| H37Rv AE1001 ΔRv3200c::comp $DLM^R$ col7 | SAMN66227855 | SRR42373486 |
| H37Rv AE1001 ΔRv3200c::comp $DLM^R$ col8 | SAMN66227856 | SRR42373485 |
| H37Rv AE1001 ΔRv3200c::comp $DLM^R$ col9 | SAMN66227857 | SRR42373484 |

† Previously generated data[3]. BioProject accession: PRJNA923717.
